# Robust 2D and 3D cell tracking across imaging modalities and cell types

**DOI:** 10.64898/2026.12.17.774792

**Authors:** Taichi Kanazawa, Akira Funahashi

## Abstract

Cell tracking is central to understanding the cellular spatiotemporal dynamics. However, developing a general-purpose cell tracking method applicable across diverse cell types and imaging modalities remains challenging, because morphological changes and irregular motion during cell division complicate cell tracking. In this study, we propose a cell tracking method, TL**^2^**-track, for time-lapse microscopy images that combines a cell division-aware segmentation model with a combinatorial optimization framework that takes into account the uncertainty in cell detection and linking. We evaluated TL**^2^**-track on 11 publicly available 2D and 3D datasets from the Cell Tracking Challenge; they covered diverse cell types and imaging modalities. TL**^2^**-track achieved state-of-the-art tracking accuracy in both dataset types. Owing to its versatility, TL**^2^**-track has the potential to facilitate quantitative analyses in a broad range of life science research.

---

During development (including morphogenesis), homeostasis, and disease progression, cells divide, migrate, differentiate, and die, and it is important to capture their spatiotemporal dynamics [1–6]. Recent live-cell imaging technologies have enabled the acquisition of large-scale datasets with high spatial and time resolution [7–12], and cell tracking and segmentation are crucial for their quantitative analysis. Recent advances in deep learning have remarkably increased the accuracy of many tracking algorithms [13–20], but mainly single- or limited-modality datasets have been used for validation [21, 22]. The difficulty of cell tracking differs according to cell type, density, movement characteristics, morphological changes, or microscopy modality and imaging conditions. Development of robust and versatile cell tracking methods applicable to a wide range of diverse time-lapse microscopy datasets is highly desirable, but remains challenging [21].

A versatile cell tracking method requires segmentation capable of handling diverse cell morphologies and a cell linking algorithm that accounts for the complex temporal behavior. Most existing cell tracking methods treat segmentation and linking independently and combine them for each task [15, 23, 24]. This strategy relies on high segmentation accuracy, as segmentation errors can directly degrade tracking performance [25, 26]. Accurate detection of individual cells is particularly challenging in noisy, low-contrast label-free microscopy images or densely packed environments, such as a developing embryo, where boundaries between neighboring cells are often indistinct [21, 27].

Cell tracking must account for cell division, which involves drastic morphological changes and irregular movements [28, 29], and fundamentally alters the correspondence between cells across frames, as one cell gives rise to two daughter cells. Conventional one-to-one matching is insufficient to capture such complex events, and they are addressed by introducing event-specific thresholds or manually designed rules [14, 23], which often require additional tuning when applied to different cell types or imaging conditions.

In this study, we propose a framework for <u>T</u>racking <u>L</u>ive-cell <u>T</u>ime-<u>L</u>apse microscopy (TL^2^-track), designed to achieve robust performance in cell and cell nucleus tracking across diverse 2D and 3D microscopy modalities. Instead of finalizing detections on the basis of a single confidence threshold before linking, TL^2^-track retains detections as candidates associated with confidence scores, and jointly evaluates detection candidates and their temporal associations. Therefore, the decisions of TL^2^-track take into account temporal consistency, even for candidates whose validity is difficult to determine from single-frame information alone. TL^2^-track also incorporates a dedicated detection module for dividing cells and a link-score that exploits the symmetry of daughter cells with respect to the division plane, enabling flexible handling of the irregular movements and morphological changes characteristic of cell division.

TL^2^-track demonstrates robust performance across diverse datasets from the Cell Tracking Challenge (CTC) [21, 30, 31], covering fluorescence, bright-field, differential interference contrast, and phase-contrast microscopy. It achieves the highest average tracking accuracy on 2D and 3D datasets and on an individual *Caenorhabditis elegans* dataset, which is known to be particularly challenging due to its large number of cells. Owing to its versatility, robustness, and high accuracy, TL^2^-track has the potential to serve as a fundamental tool for cell biological research.

## Results

### TL^2^-track Overview

We developed a cell tracking framework that explicitly considers uncertainty in cell detection and linking (Fig. 1). Datasets for evaluation included 2D and 3D images acquired by different microscopy modalities (Fig. 1a). TL^2^-track consists of a single deep-learning model for cell candidate detection, cell division detection, and cell linking, followed by segmentation mask generation (Fig. 1b). TL^2^-track sequentially processes time-series images. First, on the basis of the local maxima in the predicted heatmap representing cell centers, cell candidates are detected as bounding boxes (bboxes) with confidence scores. The detections from the cell division detector are treated as daughter-cell candidates. Next, cell linking is performed using integer programming based on model outputs (detection confidence and bbox matching) (Fig. 1c). Each cell candidate (except daughter cells) is assigned to either migration or unmatched hypothesis group, and each daughter-cell candidate is assigned to migration, division, or unmatched. Unmatched candidates with low detection confidence are classified as false positives, and the remaining candidates are assigned to frame-in (i.e., entering the field of view) cells. Finally, segmentation masks are generated for each cell candidate except false positives (Fig. 1d).

**Fig. 1:**
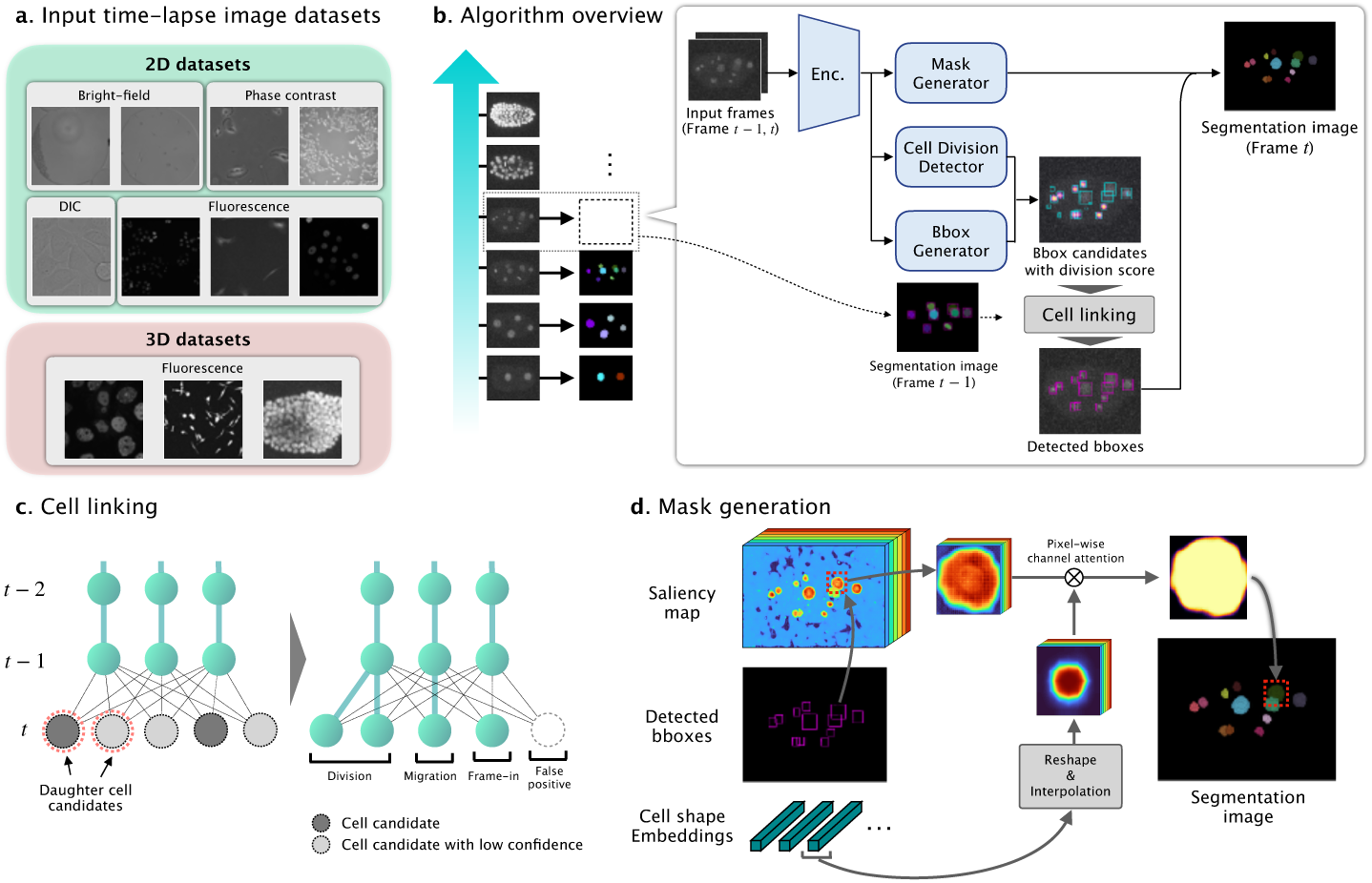
TL^2^-track overview. **a.** Datasets for evaluation include 2D and 3D images acquired using bright-field, phase-contrast, differential interference contrast (DIC), and fluorescence microscopy. **b.** The deep-learning model consists of Encoder (Enc), Bbox Generator, Cell Division Detector, and Mask Generator. Cells are tracked sequentially in consecutive frames. For tracking in frame *t*, Bbox Generator and Cell Division Detector first output bboxes with cell candidates. Cell Division Detector assigns division scores to bboxes, and those with high scores are treated as daughter-cell candidates in the cell-linking step. Mask Generator produces a cell-specific segmentation mask for candidates that are linked to cells in frame *t* − 1 or determined to be frame-in cells. **c.** In cell linking, each cell detection candidate in frame *t* is assigned to one of three hypotheses: migration, division, or unmatched. Using a predefined threshold, candidates in the last group are further classified into either frame-in or false positives. **d.** Mask Generator generates an instance segmentation mask for each cell using its shape embedding (*M × S × S* or *M × S × S × S*) and the saliency map (*M × H × W* or *M × D × H × W*). The shape embedding is resized to the corresponding bbox dimensions using bilinear or trilinear interpolation, followed by a softmax operation. The resulting shape embedding acts as a pixel-wise channel attention mechanism on the saliency map within the corresponding spatial region, yielding the segmentation mask for each cell.

### Cell Division-Aware Hypothesis Scoring

TL^2^-track considers hypotheses of migration, division, and unmatched. The score of each hypothesis is calculated as the sum of the confidence scores of the cell candidates involved in the hypothesis and their link-scores. By maximizing the sum of these hypothesis scores, TL^2^-track identifies the optimal combination of hypotheses, thereby simultaneously considering the confidence of both detection and linking. For example, when two candidates have similar link-scores for the same cell at time *t* − 1, the link to the candidate with the higher detection score is preferentially selected. Calculation of the link-score is based on bbox coordinates and size rather than the similarity of appearance features, which are widely used in existing methods [13, 32]. Appearance-feature similarity was not adopted in this study for two reasons: the difficulty of learning correspondences involving cell division from appearance features, and the high annotation cost. Our goal was to develop a general-purpose method, therefore we chose not to rely on appearance features. Another possible choice is the Euclidean distance between object centers. However, this distance does not account for cell size and is not normalized with respect to object size, making it unsuitable as a score for comparing hypotheses in TL^2^-track. As the link-score, TL^2^-track uses Distance-IoU (DIoU), a metric originally proposed as a loss function for object detection [33].

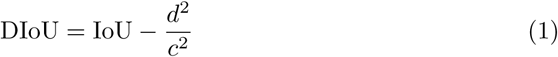

where *d* is the Euclidean distance between two bounding boxes, and *c* is the diagonal length of the smallest enclosing box covering both bounding boxes. IoU is calculated as the ratio of the intersection area to the union area of the two bboxes. Both DIoU and IoU are metrics for evaluating the overlap between bboxes. However, when bboxes do not overlap, IoU becomes uniformly zero. In contrast, DIoU evaluate the correspondence between non-overlapping bboxes from the distance between their centers (Fig. 2a).

**Fig. 2:**
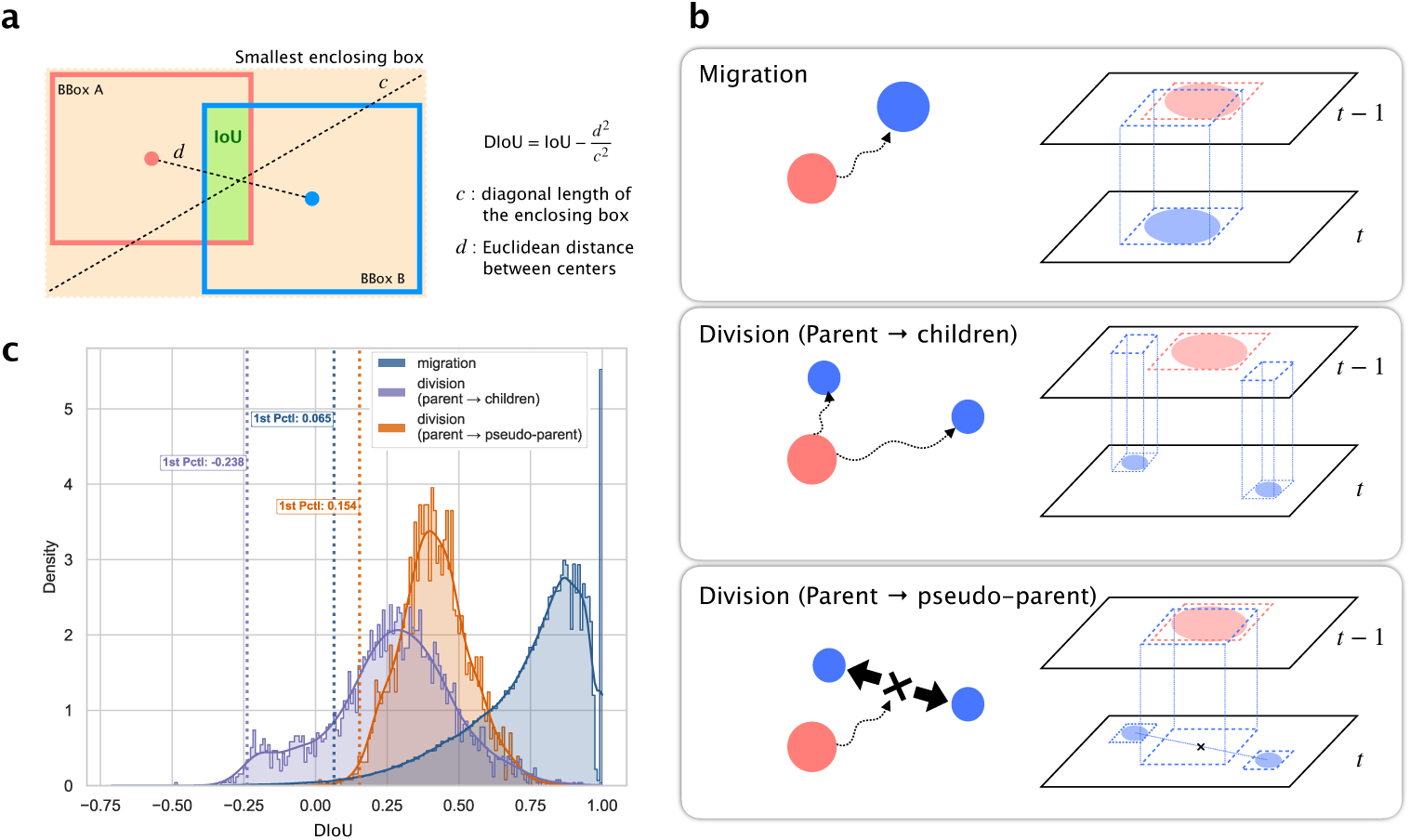
DIoU metric as a link-score. **a.** DIoU is computed by subtracting from the IoU the distance between bbox centers normalized by the diagonal length of the smallest enclosing box covering both bboxes. **b.** As a link-score, DIoU represents correspondences between cells from frame *t* − 1 to *t*. Top: DIoU between bboxes is calculated for a cell that migrates but does not divide. In the patterns below, DIoU is calculated for a dividing cell. Middle: DIoU is calculated between the parent cell and its two daughter cells. Bottom: DIoU is calculated between the parent cell and a pseudo-parent bbox generated from the two daughter cells. The pseudo-parent bbox is a hypothetical bbox defined under the assumption that the two daughter cells move symmetrically with respect to the division plane during cell division. It is centered at the midpoint between the two daughter cells and its size corresponds to the sum of their sizes. **c.** Distributions of DIoU values for each pattern shown in (**b**); Eight publicly available 2D datasets from the Cell Tracking Challenge were used.

DIoU values between corresponding cells across consecutive frames (upper panel of Fig. 2b) in the eight 2D training datasets of the CTC, based on the publicly available tracking annotations, are shown in Fig. 2c. DIoU was *>* 0.5 for many migration events (median: 0.7936, 1st percentile: 0.0651), suggesting that correspondence can be established using DIoU between consecutive frames. In contrast, DIoU remained low for many correspondences caused by cell division (median: 0.2774, 1st percentile: *−*0.2383). This is presumably because daughter cells move irregularly away from the position of the parent cell due to cell division-specific forces (middle panel of Fig. 2b). In many cases, forces act in opposite directions along the division axis, separating the two daughter cells from each other [28, 29]. On the basis of this characteristic, the two daughter cells are expected to be located approximately symmetrically with respect to the division plane. Therefore, as shown in the bottom panel of Fig. 2b, we define a pseudo-parent cell whose center is the midpoint between the centers of the two daughter cells, and whose width and height are the sums of the widths and heights of the two daughter-cell bboxes, respectively. When the DIoU between the parent cell at the time of division and the pseudo-parent cell was examined, DIoU was *>* 0 for many division events (median: 0.4104, 1st percentile: 0.1540). This analysis suggests that the assumption that daughter cells move approximately symmetrically with respect to the division plane is effective for establishing parent–daughter correspondences. In TL^2^-track, the DIoU between the bboxes of consecutive detections is used for migration, whereas for division hypotheses, the DIoU is computed between the parent cell and a pseudo-parent cell. Thus, migration and division can be evaluated in a unified manner using link-scores based on the same DIoU measure and handled within a single mathematically formulated optimization problem.

### Cell Tracking Challenge Benchmarking

We evaluated TL^2^-track on eight 2D datasets provided by the CTC (Supplementary Table 1), which contain images of various types of cells or cell nuclei acquired using diverse microscopy modalities (Fig. 1a). Only publicly available training datasets with annotations were used for model training, and performance was evaluated on independent test data without annotations publicly available through the evaluation server. TL^2^-track accurately detected and tracked not only round nuclei, such as those in Fluo-N2DH-GOWT1, but also irregularly shaped cells, such as those in PhC-C2DL-PSC (Fig. 3a). We compared the tracking accuracy of TL^2^-track with that of methods whose results for these datasets were registered on the CTC evaluation server. Performance was evaluated using OP_CTB_ (hereafter referred to as OP), calculated as the average of SEG (segmentation accuracy) and TRA (tracking accuracy). TL^2^-track achieved the highest mean OP across the eight 2D datasets (Fig. 3c). We also applied TL^2^-track to three publicly available 3D fluorescence microscopy datasets from the CTC (Supplementary Table 1, Fig. 1a, Fig. 3b). TL^2^-track also achieved the highest mean OP across these datasets (Fig. 3d).

**Fig. 3:**
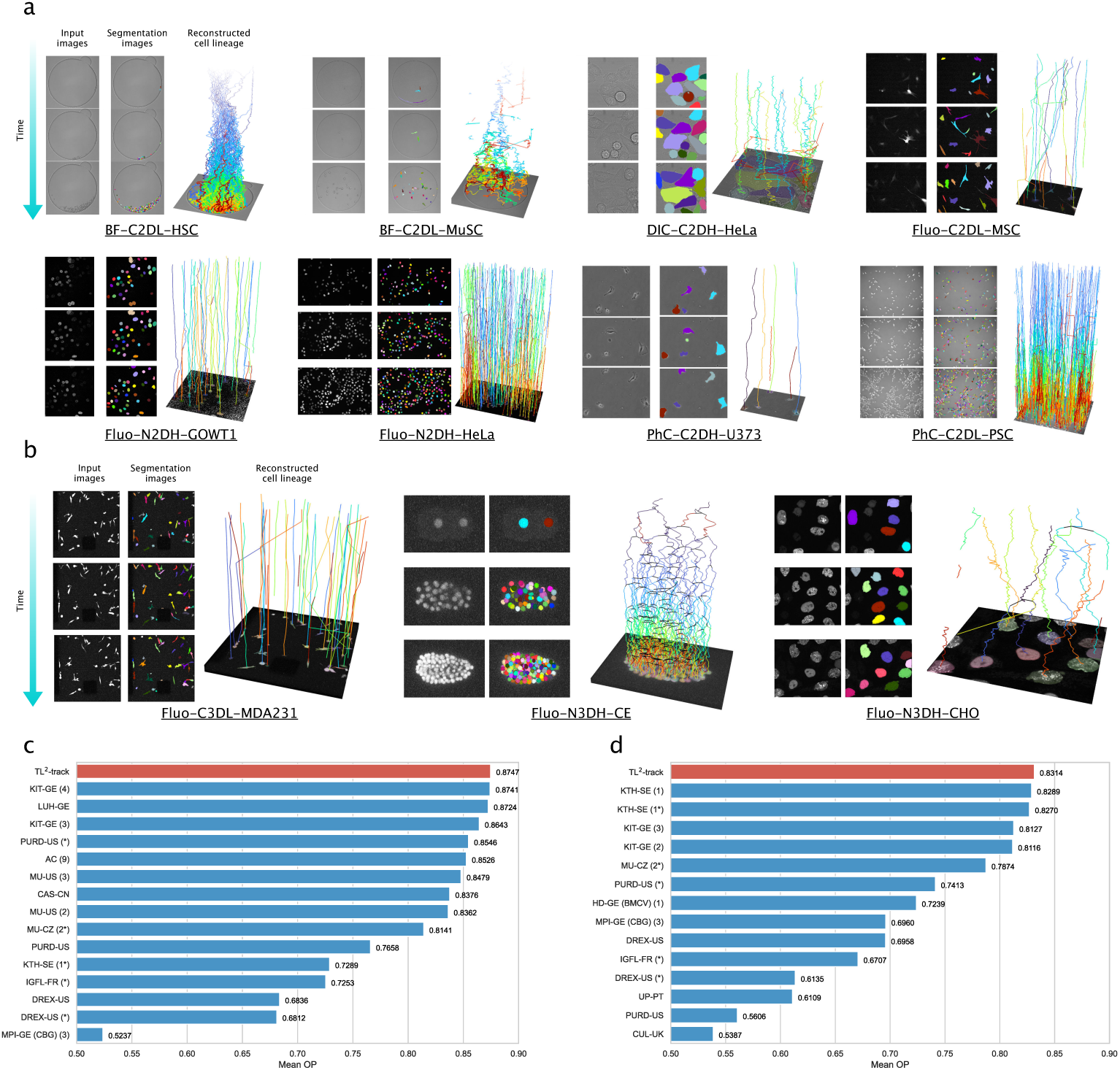
Segmentation images and reconstructed cell lineages obtained by TL^2^-track for the Cell Tracking Challenge (CTC) publicly available datasets and comparison of TL^2^-track performance with those of other methods. **a.** 2D datasets. Cells are color-coded according to the unique labels assigned to individual lineages by cell tracking. **b.** 3D datasets. **c, d.** Comparison of TL^2^-track with the methods whose results on all datasets were submitted to the CTC test server and are registered on the leaderboard. Datasets in (**c**) are the same as in (**a**) and those in (**d**) are the same as in (**b**). Methods are named as in https://celltrackingchallenge.net/participants. Numbers in parentheses indicate multiple submissions, and an asterisk (*) denotes a generalizable version of the corresponding method, as defined by the CTC. In (**c**) and (**d**), the OP accuracy metric was averaged across 8 (**c**) or 3 (**d**) datasets.

To further contextualize the performance of TL^2^-track, Supplementary Fig. 1 presents comparisons with previously published state-of-the-art methods (Supplementary Table 2). Brief descriptions of the methods included in these comparisons are provided in Supplementary Table 2. TL^2^-track achieved comparable or superior tracking accuracy on most datasets, demonstrating high tracking accuracy regardless of cell type or imaging modality. The leaderboard available on the CTC website (https://celltrackingchallenge.net/latest-ctb-results/) also includes results from methods reported for only a single dataset. TL^2^-track achieved top-3 performance on 7 datasets (OP and SEG: Fluo-N3DH-CE and PhC-C2DH-U373; SEG: BF-C2DL-HSC, DIC-C2DH-HeLa, and Fluo-N3DH-CHO; TRA: Fluo-N2DL-HeLa and PhC-C2DL-PSC). These results demonstrate that TL^2^-track is not only broadly applicable to diverse datasets but also achieves state-of-the-art accuracy on individual datasets. In contrast, TL^2^-track showed relatively low SEG score on Fluo-C2DL-MSC and Fluo-C3DL-MDA231. The CTC generates the ground truth by integrating manual annotations from three annotators; notably, these two datasets had the largest inter-annotator variability [21]. The lower accuracy of TL^2^-track on these datasets may therefore be attributable to ambiguity in the ground-truth tracking annotations themselves. We then focused on the Fluo-N3DH-CE dataset, which captures embryonic development of *C. elegans* and is widely used as a benchmark for cell tracking. It is characterized by an extremely high cell density and a high frequency of cell division [21]. Among state-of-the-art methods, including CELLECT [13] (denoted as THU-CN(3)), Ultrack [14] (CZB-US), and OrganoidTracker 2.0 [34] (AMOLF-NL), TL^2^-track achieved the highest accuracy (Supplementary Fig. 1), demonstrating its usefulness for challenging datasets with densely distributed cells in 3D.

High processing speed is also an essential requirement for a tracking framework. The processing time was 1–3 s per frame for most datasets (Supplementary Table 3); as the temporal resolution of all datasets was at least 5 min, TL^2^-track performance was satisfactory for real-time processing. The processing time was relatively long for Fluo-N2DL-HeLa (9.94 s per frame), PhC-C2DL-PSC (8.21 s per frame), and Fluo-N3DH-CE (12.48 s per frame). These datasets have substantially higher frequencies of cell division than the other datasets [21]. When multiple cell divisions occur within the same frame, the linking process must consider division hypotheses for multiple combinations of daughter-cell candidates. Since these hypotheses account for pairs of daughter-cell candidates, the number of division hypotheses grows quadratically with the number of these candidates. This combinatorial increase may contribute to longer processing times in datasets with high cell division frequencies.

Next, we compared the processing time of TL^2^-track and CELLECT [13] on the Fluo-N3DH-CE dataset, which contains a particularly large number of cells and therefore has a high computational cost, using the same GPU environment (a single NVIDIA A100 GPU with 80 GB of GPU memory). CELLECT was proposed for efficient tracking on large-scale 3D datasets and achieved the second-highest performance after TL^2^-track on the Fluo-N3DH-CE dataset. The processing time was 12.48 s per frame for TL^2^-track, and 16.16 s per frame for CELLECT. One possible reason is that CELLECT uses multiple models for tracking, whereas TL^2^-track uses a single model. In addition, unlike methods such as CELLECT that use deep learning for cell linking, TL^2^-track requires only cell division annotations to train its tracking component. This reduces the annotation burden associated with learning cell associations while enabling accurate tracking that explicitly accounts for cell division events. Taken together, these results demonstrate that TL^2^-track achieves high accuracy and broad applicability with computational efficiency and modest annotation requirements.

## Discussion

In this study, we proposed TL^2^-track, a method for accurate and efficient cell segmentation and tracking in time-lapse data acquired from diverse biological species and imaging modalities. TL^2^-track uses a deep-learning model for segmentation with cell division detection and an integer programming-based optimization framework for cell linking. TL^2^-track achieved the highest average accuracy on the tested 2D and 3D datasets from the CTC.

A key factor underlying the high tracking performance of TL^2^-track is its ability to take into account the uncertainty in both cell detection and linking within a single optimization process. Rather than treating the detections produced by the deep-learning model as deterministic results, TL^2^-track jointly optimizes detection and linking hypotheses. This framework enables detections with relatively low confidence in an individual frame to be selected as valid when they are supported by consistency with neighboring frames, thereby reducing missed detections while maintaining temporally consistent tracking.

Another important factor is the introduction of a mechanism specifically designed to account for morphological changes during cell division and irregular motion of daughter cells immediately after division. TL^2^-track incorporates a division detection module specifically designed for handling both features. Because a division hypothesis is considered only when the corresponding daughter cells are detected as division candidates, false-positive division hypotheses can be suppressed. Assuming that daughter cells generated by division move symmetrically with respect to the division plane, TL^2^-track can treat cell migration and the motion associated with cell division in a unified manner through bbox similarity.

While TL^2^-track uses bbox similarity as the link-score, deep learning-based linking methods have been widely used in natural image tracking [32, 35]. These methods learn embedding vectors that represent individual objects and perform linking based on the similarity between their embeddings. In cell tracking, however, it is necessary to handle parent–daughter relationships together with correspondences resulting from cell migration. Because the appearance of a cell can change dramatically during division, appearance-based linking may be challenging, particularly for datasets with low temporal resolution. In addition, the performance of deep-learning methods generally depends strongly on the amount of training data, and annotation of cell linking requires substantial effort and domain expertise.

With the goal of developing a general-purpose algorithm, we proposed a linking strategy based on biological knowledge, specifically the spatial density of cells and the symmetry of daughter-cell motion during division. TL^2^-track training requires only annotations of cell segmentation and daughter-cell locations, but not those of cell linking. Our results demonstrate that parent–daughter correspondences arising from cell division can be accurately established on the basis of the assumption that daughter cells move symmetrically with respect to the division plane.

Recent advances in deep learning are shifting toward general-purpose models that leverage large and diverse datasets to learn feature representations that are less dependent on imaging modality or target object [36–39]. Recent microscopy studies such as *µ*SAM and CellSAM [40, 41] have demonstrated the potential of this paradigm by improving segmentation performance across diverse cell imaging conditions. Foundation models pretrained on large-scale datasets provide general-purpose visual representations that can serve as backbones for a wide range of tasks. In contrast, this study focused on the design and optimization of task-specific methods for cell segmentation and tracking. The two approaches are therefore complementary and address different aspects of the overall system. In particular, the development of foundation models for 3D microscopy image analysis and time-lapse imaging remains an emerging research area. Integrating TL^2^-track with these developments may further advance cell tracking and analysis.

Some limitations of TL^2^-track provide opportunities for further improvement. (i) Because the linking strategy is based on cell position and size, linking may become inaccurate for rapidly moving cells. Potential approaches to address this limitation include global optimization over entire time sequences and the incorporation of explicit motion models, as explored in previous studies [23, 24, 32]. (ii) Rare events such as cell fusion and divisions producing three or more daughter cells may be important [42, 43] but are not included in the datasets used in this study. Within the integer programming-based optimization framework used by TL^2^-track, such events could be incorporated in a unified manner by defining them as additional candidate hypotheses. In summary, generalizable cell tracking across diverse microscopy images was achieved in this study by integrating segmentation, cell division detection, and temporal linking using biological knowledge of cell dynamics. Incorporation of a wider range of cellular events and integration of general-purpose image representations from foundation models may further extend the applicability of the developed framework to cell dynamics analysis across different species and imaging modalities. By explicitly incorporating biological knowledge into an optimization problem, our framework provides a new approach for quantifying cellular dynamics that are difficult to capture from image appearance alone. These results highlight the potential of TL^2^-track to develop into a foundational technology not only for developmental biology but also for a broad range of cell biology research.

## Methods

### Cell Tracking Challenge Benchmark

For each CTC dataset, two time-series image sequences are publicly available as training data, and full manually generated tracking information is provided as point-based annotations (Gold Truth, GT) for all datasets selected for this study. All selected datasets also include Silver Truth, which comprises computer-generated segmentation annotations combined from high-performing benchmarked methods, guided by detecting GT in the training sequences [21]. Ground truth annotations for the test data are not publicly available; instead, results and software are submitted to the evaluation server and are independently evaluated using hidden ground truth annotations. Detailed results are available at https://celltrackingchallenge.net/latest-ctb-results.

### Integer Programming-Based Cell Linking in TL^2^-track

In the first stage, the Hungarian algorithm is used for one-to-one matching without considering cell division (Supplementary Fig. 2, step 1). Matched pairs with high DIoU values are accepted as established. As the number of cells increases, the number of hypotheses to be considered also increases; therefore, removing pairs that are highly likely to represent migration during the first stage is important for reducing computational cost.

In the second stage, a score is assigned to each hypothesis, and the problem is formulated as a score maximization problem (Supplementary Fig. 2, steps 2 and 3). For each detection candidate in frame *t*, migration, division, frame-in, and false positive hypotheses are considered. For each detection in frame *t* − 1, migration, division, and frame-out hypotheses are considered. For datasets with few or no cell division events in the training data (Fluo-C2DL-MSC, Fluo-N2DH-GOWT1, PhC-C2DH-U373, and Fluo-C3DL-MDA231), division hypotheses are not considered. The optimal combination of hypotheses is determined by integer programming. To suppress false-positive division events, the division hypothesis is considered only when the mean division score of the daughter cells under consideration exceeds a predefined threshold. To prevent distant cells from being matched, candidate correspondences are restricted to eight neighboring cells.

When *m* cells are present at time *t* − 1 and *n* cells are present at time *t*, we construct a constraint matrix **A** *∈* {0, 1}^(*m+n*)×*K*^, where K is the number of possible correspondence hypotheses. Each column represents a hypothesis, with entries set to 1 for the cells involved in migration (two cells), division (one parent and two daughter cells), frame-in (one cell at time *t*), or frame-out (one cell at time *t* − 1), and 0 otherwise. The element *A_ik_* (*i ∈* {1, …, *m* + *n*}, *k ∈* {1, …, *K*}) is defined as

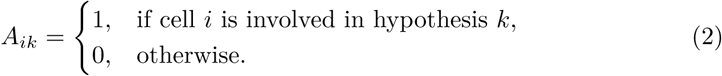

For each hypothesis *k*, we define a score *s_k_* and determine the optimal cell correspondences by solving the following integer programming problem with decision variables **x** *∈* {0, 1}^*K*^. The constraint **Ax** = **1** ensures that each cell is involved in exactly one selected hypothesis.

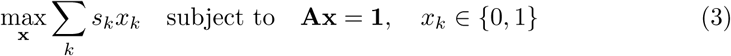

We solve this problem using the Gurobi solver [44].

The score of each hypothesis is calculated on the basis of the link-score and detection-score. For a migration hypothesis, it is the sum of the DIoU between the corresponding cells and their detection scores. For a division hypothesis, it is the sum of twice the DIoU between the corresponding parent cell and pseudo-parent cell (because two daughter-cell candidates are involved) and the detection scores of the two daughter-cell candidates. For the frame-out hypothesis, we use the minimum possible DIoU value of *−*1, whereas for the frame-in hypothesis, we use the sum of the detection-score threshold and link-score threshold described below. Even for candidate migrating cells, if their DIoU falls below the link-score threshold determined using validation data for each dataset, they are treated as unmatched cell candidates.

### Model Architecture

Taking two consecutive image frames as input, a model simultaneously performs cell division detection and instance segmentation (Supplementary Fig. 3). It consists of a single Encoder and two Decoders, and is based on a modified version of ERFNet [45], which provides a lightweight architecture with a large receptive field. For 3D datasets, considering the high anisotropy along the z-axis, we introduced anisotropic convolutions and restricted downsampling and upsampling to the x-y plane to preserve the spatial resolution along the z-axis. This enables efficient feature extraction from images with low spatial resolution along the z-axis at a reduced computational cost.

The model detects object centers and performs instance segmentation of individual cells on the basis of their size and shape embedded at the detected center locations. One Decoder predicts a cell-center probability map, a daughter-cell-center probability map, and an *M* -channel saliency map used to generate segmentation masks, and the other Decoder predicts shape embeddings and bbox offsets at each spatial location.

Inspired by the object detection method FCOS [46], the bbox offset represents the bbox enclosing each cell and is represented by a vector of length 4 for 2D images and 6 for 3D images. Each element represents the distance from the predicted location to the corresponding edge of the bbox. The position and size of the bbox enclosing each cell can therefore be represented from the predicted center location and bbox offset.

Shape embeddings are used to selectively extract the regions of the saliency map corresponding to individual cells. The saliency map represents local shape information of cells at the pixel level, whereas the shape embedding represents channel-wise weights specific to each target cell at a lower spatial resolution. The shape embedding is represented as an *M × S × S* vector in 2D or an *M × S × S × S* vector in 3D, with the M channels representing cell-specific weights. This division of roles between the shape embedding and saliency map makes it possible to selectively emphasize regions corresponding to individual cells while preserving local shape information in the saliency map. In particular, in densely packed regions, even when the saliency maps of adjacent cells are spatially close to each other, the channel-wise weighting provided by the shape embedding is expected to distinguish the target cell and prevent multiple cells from being merged into a single segmentation result. We set *M* = 4*, S* = 7 for 2D and *M* = 6*, S* = 7 for 3D.

During inference, the locations of normal-cell and daughter-cell candidates are first identified as local maxima in the cell-center probability map and daughter-cell-center probability map, respectively, and are then detected as bboxes on the basis of the bbox offsets. For candidates adopted as cells after the linking, segmentation masks are generated that are based on the saliency map and the shape embedding for each cell (Fig. 1d). Specifically, the region of the saliency map corresponding to each bbox is cropped, the shape embedding at the detected cell center is obtained, and bilinear (for 2D) or trilinear (for 3D) interpolation is applied to match the bbox size. To obtain the relative weight of each channel, a channel-wise softmax is applied to the shape embedding interpolated to the bbox size. Element-wise multiplication is performed between the corresponding channels of the shape embedding and saliency map, and a weighted sum is taken along the channel dimension to generate the segmentation mask for each cell. Given the shape embedding **S***_k_* for cell *k* and the saliency map **A**, the mask *M̂_k_* is predicted as

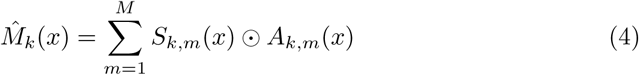

where *x* is a spatial location within the bbox, *S_k,m_*(*x*) is the value at location *x* in the *m*-th channel of the shape embedding for cell *k*, and *A_k,m_*(*x*) is the value at location *x* in the *m*-th channel of the saliency map cropped to the bbox size. A segmentation mask with the bbox size is obtained for each cell. The predicted masks within the bboxes are placed at their corresponding locations in the original image to generate the full-image instance segmentation result.

### Model Training

The model is optimized using the multi-task loss (*L*), consisting the center detection loss *L_center_*, division center detection loss *L_division_*, bbox regression loss *L_bbox_*, and segmentation mask loss *L_mask_*:

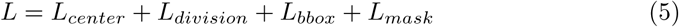

The ground truth for *L_center_* is a heatmap based on the centerness of each object. Object centerness is defined on the basis of the distances from each pixel to the edges of the object’s bbox and is calculated as follows:

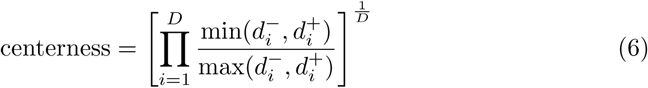

where *D ∈* {2, 3} is the dimensionality of the input image, and *d_i_^−^* and *d_i_*^+^, are the distances from each pixel to the two edges of the bbox along dimension *i*. Thus, pixels near the center of the bbox have high centerness because the distances in each direction are balanced, whereas the value decreases toward the bbox boundaries. The centerness calculated for each object is assigned to its corresponding region in the ground truth heatmap, and the background is set to zero. The centerness values are then normalized by the maximum value for each object so that the region around the center of each object has a value of 1. Dice loss is used to measure the error between the predicted center heatmap and the ground truth heatmap. *L_division_* is used to detect daughter cells generated by cell division. Similar to *L_center_*, it is calculated using a centerness heatmap based on the center locations of daughter cells as the ground truth, with Dice loss.

For each object to which a pixel belongs, the model predicts the distances from that pixel to the edges of the bbox. The predicted distances are transformed into positive values using the Softplus function and are then converted into bbox coordinates. For bbox regression, we combine DIoU loss (*L_diou_*) [33], which evaluates the overall spatial relationship between bboxes, with L1 loss (*L_reg_*), which evaluates the absolute error of the distances to the individual bbox edges:

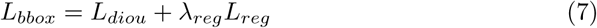

where *λ_reg_*= 0.1. To place greater emphasis on predictions near the object center while still using regions away from the center for training, the centerness of each pixel is used as a loss weight. This gradually reduces the contribution of pixels farther from the center while incorporating bbox information from the entire object region into training. Pixels with centerness below 0.5 are excluded from the bbox regression loss. Thus, while predictions near the center are emphasized, multiple pixels outside the center region are not ignored but used to train bbox regression.

The mask loss is calculated between the predicted mask of each cell generated using the saliency map and shape embedding, and the corresponding ground truth mask. The shape embedding is extracted using the center location of each cell obtained from the annotations and combined with the saliency map cropped from the corresponding bbox region to generate the predicted mask. Binary Cross-Entropy loss is then applied between the predicted mask and the ground truth mask.

The CTC datasets contain segmentation annotations and tracking annotations including parent–daughter relationships. Training the deep-learning model that constitutes TL^2^-track requires instance segmentation and daughter-cell annotations. To ensure training stability, we used a two-stage training strategy. In the first stage, instance segmentation was trained using incomplete segmentation annotations publicly available as Silver Truth data; 25% of the dataset was reserved for validation. The number of training epochs was determined according to the dataset size. We used 100 epochs for the number of training frames *>* 500 (2D datasets) or *>* 50 (3D datasets), and 500 epochs otherwise. The input image size was determined on the basis of the minimum object size in the training annotations. For 2D datasets, the input size was set to (1024, 1024) when the maximum bbox side length exceeded 512, and to (512, 512) otherwise. For 3D datasets, the input size was set to (32, 512, 512) when the maximum bbox side length exceeded 256, and to (32, 256, 256) otherwise. AMSGrad [47] was used for parameter optimization with an initial learning rate of 0.0001 and weight decay of 0.0001. In the second stage, joint training of instance segmentation and cell division detection was performed using the weights of the segmentation-only model as initialization. For datasets with few or no cell division events in the training data the cell division detection module was not trained. To train with accurate cell locations, fully manually annotated center positions were used. Generating the heatmaps used as training targets for cell detection requires object bboxes. Segmentation mask annotations were unavailable for some cells, and self-training was performed for such cells using model outputs as pseudo-labels. Specifically, heatmaps were generated using the center coordinates provided by the annotations and the object sizes predicted by the model, and the cell center probability map was trained on the basis of these heatmaps. Training was performed for 50 epochs for all 2D datasets. For 3D datasets, 25 epochs were used when the number of training frames exceeded 50, and 50 epochs otherwise. AMSGrad was used for parameter optimization, with an initial learning rate of 0.0001 and weight decay of 0.0001 for the final layer; for the other layers, the parameters with an initial learning rate of 0.00001 and weight decay of 0.1.

### Score Calibration and Hyperparameter Tuning

The center and division probabilities output by the model are optimized to minimize the training loss, and ideally, detections with higher predicted probabilities are expected to agree better with the ground truth. However, prediction probabilities output by neural networks do not necessarily reflect the actual accuracy of detection [48, 49]. Because TL^2^-track selects among multiple detection hypotheses on the basis of their confidence during linking, it is important to calibrate the predicted scores so that they appropriately reflect detection accuracy. Therefore, we calibrated the cell center and division probabilities on the basis of the method proposed in [49]. Before applying the sigmoid function to the logit *p*, we applied a linear transformation:

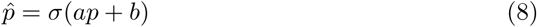

where *p̂* is the calibrated score, *a* is a scale parameter, *b* is a shift parameter, *σ*(*·*) is the sigmoid function. The parameters *a, b* were learned using the IoU between the detection results and ground truth annotations as the target value, so that the predicted detection scores reflected the agreement between the detections and the ground truth. To minimize the Binary Cross-Entropy loss between *p̂* and the IoU, L-BFGS [50] was used to optimize *a* and *b*. Thus, detections with higher IoU were assigned higher probabilities.

The hyperparameters object score threshold and link-score threshold were determined using validation data. The former was determined to maximize the DET metric. This threshold is used to classify unmatched cell candidates after linking as either false positives or valid frame-in detections. The latter was determined from the distribution in the training data as min(0, DIoU_1_), where DIoU_1_ is the lower 1% boundary value of DIoU among the ground truth links in the dataset, i.e. it is the minimum DIoU required to correctly track 99% of the links. The lower 1% boundary was *>* 0 in most datasets, indicating relatively high DIoU values. Thus, TL^2^-track accepts hypotheses selected as the optimization result when their overlap is *>* 0. In datasets with large cell displacement and consequently little overlap between object regions across frames, the threshold is lowered accordingly. When a cell division hypothesis is selected as the optimal solution of the integer programming problem, it is accepted without applying a link-score threshold.

### Evaluation Metrics

TRA, DET, SEG, and OP_CTB_ were used to evaluate tracking performance [31, 51]. TRA evaluates the predicted tracking result by representing the resulting lineage tree as a graph and measuring the cost of editing it into the ground truth lineage tree. TRA is defined as

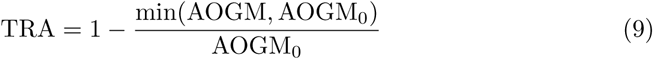

where AOGM (Acyclic Oriented Graphs Matching) is the cost of editing the predicted lineage tree into the ground truth lineage tree and AOGM_0_ is the cost of constructing the ground truth lineage tree from scratch. AOGM is defined as in [51]

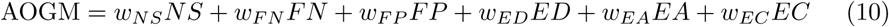

where NS is split-vertex operations, FN is addition of vertices, FP is deletion of vertices, ED is edge deletion operations, EA is edge addition operations, and EC is edge semantic-change operations. The weights are defined on the basis of the cost of each correction as *w_NS_*= 5*, w_FN_* = 10*, w_FP_* = 1*, w_ED_*= 1*, w_EA_* = 1.5*, w_EC_* = 1.

DET evaluates detection performance only and was used for hyperparameter tuning with validation data. Similar to TRA, DET is based on AOGM, but because it does not consider tracking performance, it is defined by excluding the edge-operation terms from eq. (10).

SEG evaluates how well the predicted segmentation regions agree with the ground truth object regions. For each annotated segmentation region *R*, only predicted objects *S* covering at least 50% of the *R* area are considered corresponding objects, and the mean IoU over the ground truth masks is calculated. SEG evaluates how accurately object shapes are predicted after the objects themselves have been successfully detected.

In the CTC, the overall performance OP_CTB_ is used to compare the overall accuracy of segmentation and tracking. It is computed by averaging the corresponding SEG and TRA values: OP_CTB_= 0.5(SEG + TRA).

## Code availability

The code used in this paper is available at https://github.com/funalab/TL2-track.

## Acknowledgements

This work was supported by JSPS KAKENHI, Japan Grant Number 25H01172 to A.F., and JSPS KAKENHI Grant Number 26KJ1947 to T.K.

## Author contributions

T.K. and A.F. designed the conceptual idea and the study. T.K. implemented the algorithm. T.K., and A.F. wrote the manuscript.

---

**Supplementary Table 1:** Cell tracking challenge (CTC) datasets used in this work.

|  | Dataset | Description | Time step (min) |
|---|---|---|---|
| 2D | BF-C2DL-HSC | Mouse hematopoietic stem cells | 5 |
|  | BF-C2DL-MuSC | Mouse muscle stem cells | 5 |
|  | DIC-C2DH-HeLa | HeLa cells | 10 |
|  | Fluo-C2DL-MSC | Rat mesenchymal stem cells | 20 |
|  | Fluo-N2DH-GOWT1 | Mouse embryonic stem cell nuclei | 5 |
|  | Fluo-N2DL-HeLa | HeLa cell nuclei | 30 |
|  | PhC-C2DH-U373 | Human glioblastoma–astrocytoma cells | 15 |
|  | PhC-C2DL-PSC | Pancreatic stem cells | 10 |
| 3D | Fluo-C3DL-MDA231 | Human breast carcinoma cells | 80 |
|  | Fluo-N3DH-CE | *C. elegans* embryonic nuclei | 1 |
|  | Fluo-N3DH-CHO | Chinese hamster ovary cell nuclei | 9.5 |

<sup>1</sup>The names of the CTC datasets indicate the microscopy modality (BF, bright-field; DIC, differential interference contrast; PhC, phase contrast; Fluo, fluorescence), the primary object (C, cell; N, nucleus), the dimensionality (2D; 3D), resolution (L, low; H, high), and the cell type or species [31].

**Supplementary Table 2:** Overview of submitted cell tracking methods.

| **Method** | **CTC Team** | **Description** |
|---|---|---|
| Löffler *et al.* [52] | KIT-GE (3) | Graph-based cell tracking with automatic cor-rection of segmentation errors (The updated version of Scherr *et al.* [17]). |
| EmbedTrack [16] | KIT-GE (4) | Joint cell segmentation and tracking using learned pixel embeddings, center offsets, and clustering bandwidths. |
| MHT [18] | LUH-GE | EmbedTrack [16]-based tracking framework that estimates association uncertainty and per-forms mitosis-aware global optimization. |
| DMNet [53] | MU-US (3) | Segmentation model based on cell center detec-tion and mask prediction, with multi-step link-ing using mask IoU. |
| Scherr *et al.* [17] | KIT-GE (2) | Segmentation model based on cell and neighbor distance predictions, with graph-based tracking and motion estimation. |
| RSHN [20] | TUG-AT | Recurrent stacked hourglass network to learn temporally consistent cell embeddings for join segmentation and tracking. |
| LSTM-UNet [54] + GNN [24] | BGU-IL (5) | Segmentation model incorporating convolu-tional LSTM, with cell linking using a graph neural network. |
| Ultrack [14] | CZB-US | Segmentation model using foreground and con-tour predictions, with linking by selecting tem-porally consistent hypotheses. |
| CELLECT [13] | THU-CN (3) | Contrastive embedding learning for cell detec-tion and temporal association based on center annotations. |
| ELEPHANT [55] | IGFL-FR | Segmentation model based on ellpsoid predic-tion, with CNN-based optical flow estimation and nearest-neighbour linking. |
| Linajea [56] | JAN-US | Cell center and movement vector prediction model, with global optimization for lineage reconstruction. |
| Organoid Tracker 2.0 [34] | AMOLF-NL | Three neural networks for cell center detection, linking, and mitosis detection, with statistical-physics-based error estimation. |

**Supplementary Table 3:** Runtime of TL^2^-track for 2D and 3D datasets.

|  |  | Per Sequence (s) | Per Frame (s) |
| Dimension | Dataset |  |  |
|---|---|---|---|
| 2D | BF-C2DL-HSC | 3186.89 | 1.81 |
|  | BF-C2DL-MuSC | 2778.80 | 2.02 |
|  | DIC-C2DH-HeLa | 155.67 | 1.35 |
|  | Fluo-C2DL-MSC | 100.00 | 2.08 |
|  | Fluo-N2DH-GOWT1 | 267.29 | 2.91 |
|  | Fluo-N2DL-HeLa | 914.93 | 9.94 |
|  | PhC-C2DH-U373 | 121.80 | 1.06 |
|  | PhC-C2DL-PSC | 2463.39 | 8.21 |
| 3D | Fluo-C3DL-MDA231 | 55.05 | 4.59 |
|  | Fluo-N3DH-CE | 2059.17 | 12.48 |
|  | Fluo-N3DH-CHO | 29.27 | 0.32 |

**Supplementary Fig. 1:**
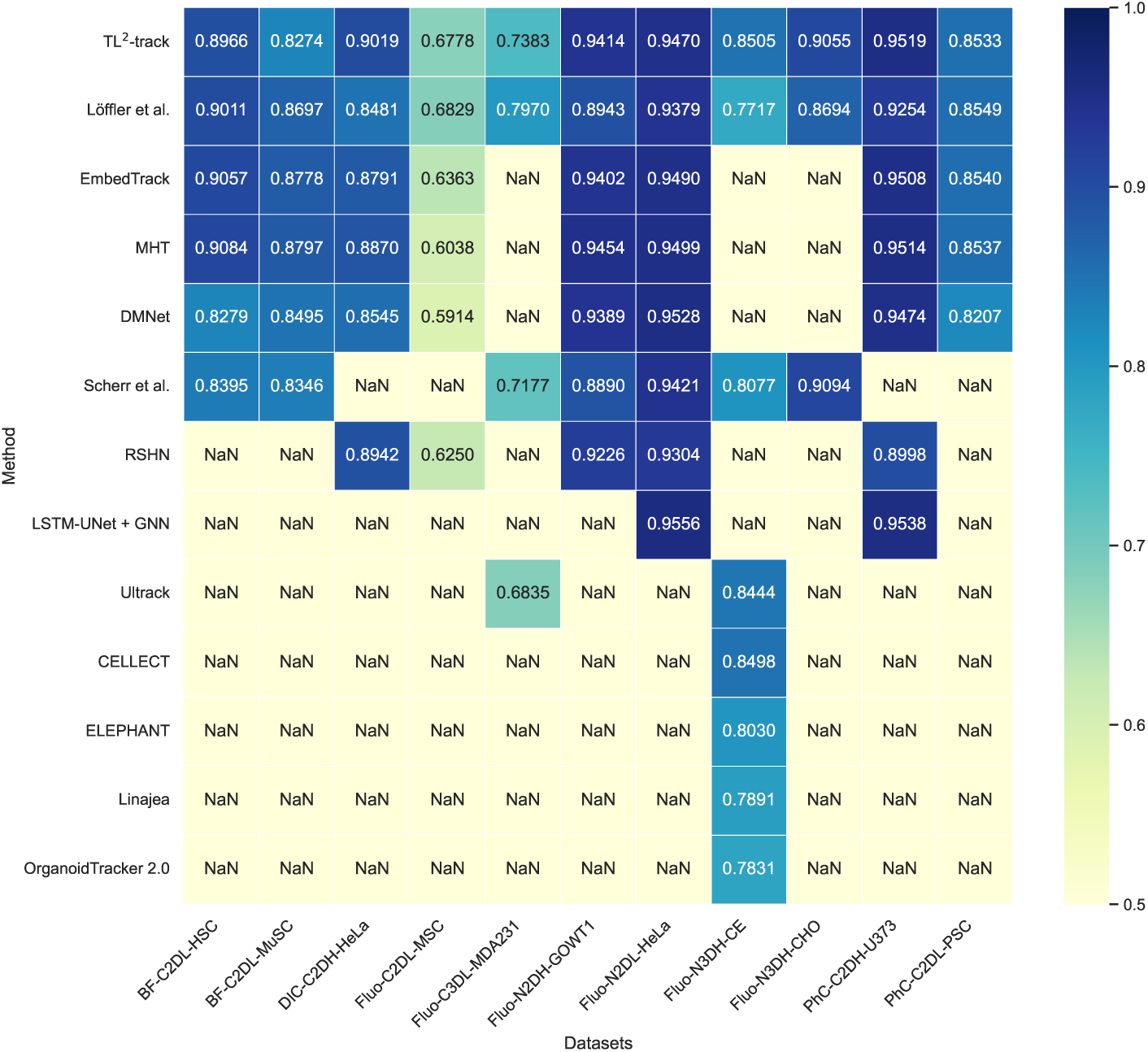
Comparison of the tracking accuracy of TL^2^-track with previously published state-of-the-art methods. The OP accuracy metric was used for performance evaluation. All reported results are from the CTC Challenge website. Brief descriptions of the compared methods are provided in Supplementary Table 2. Not all methods reported results for all datasets which are shown as NaN.

**Supplementary Fig. 2:**
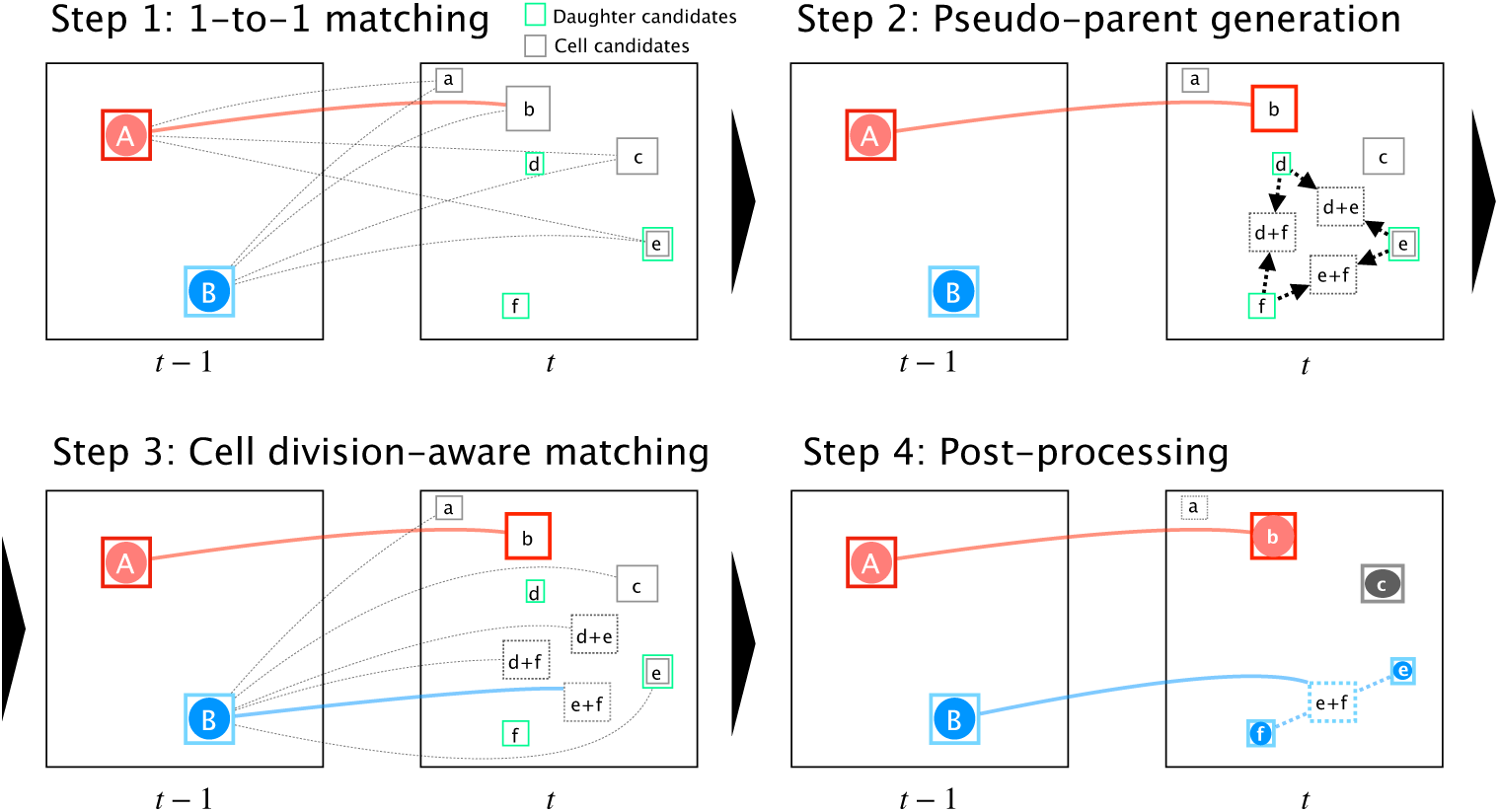
Cell linking in TL^2^-track TL^2^-track generates bboxes representing cell candidates on the basis of the predicted bbox offsets for each detected cell. At the same time, daughter-cell candidates are identified by the Cell Division Detector. Step 1: in one-to-one matching, only migration (orange line) is considered. Step 2: pseudo-parent cells (*d* + *e*, *d* + *f*, and *e* + *f*) are generated from pairs of bboxes (*d*, *e*, and *f*) detected as candidate daughter cells. Step 3: correspondences involving unmatched candidates are optimized using integer programming while considering cell division. Blue line connects matched candidates. Step 4, unmatched detections (*a*, *c*) are classified as either false positives or frame-in cells based on the detection threshold. These matching steps predict migration from *A* to *b*, division of *B* into *e* and *f*, frame-in of *c*, and *a* as a false positive.

**Supplementary Fig. 3:**
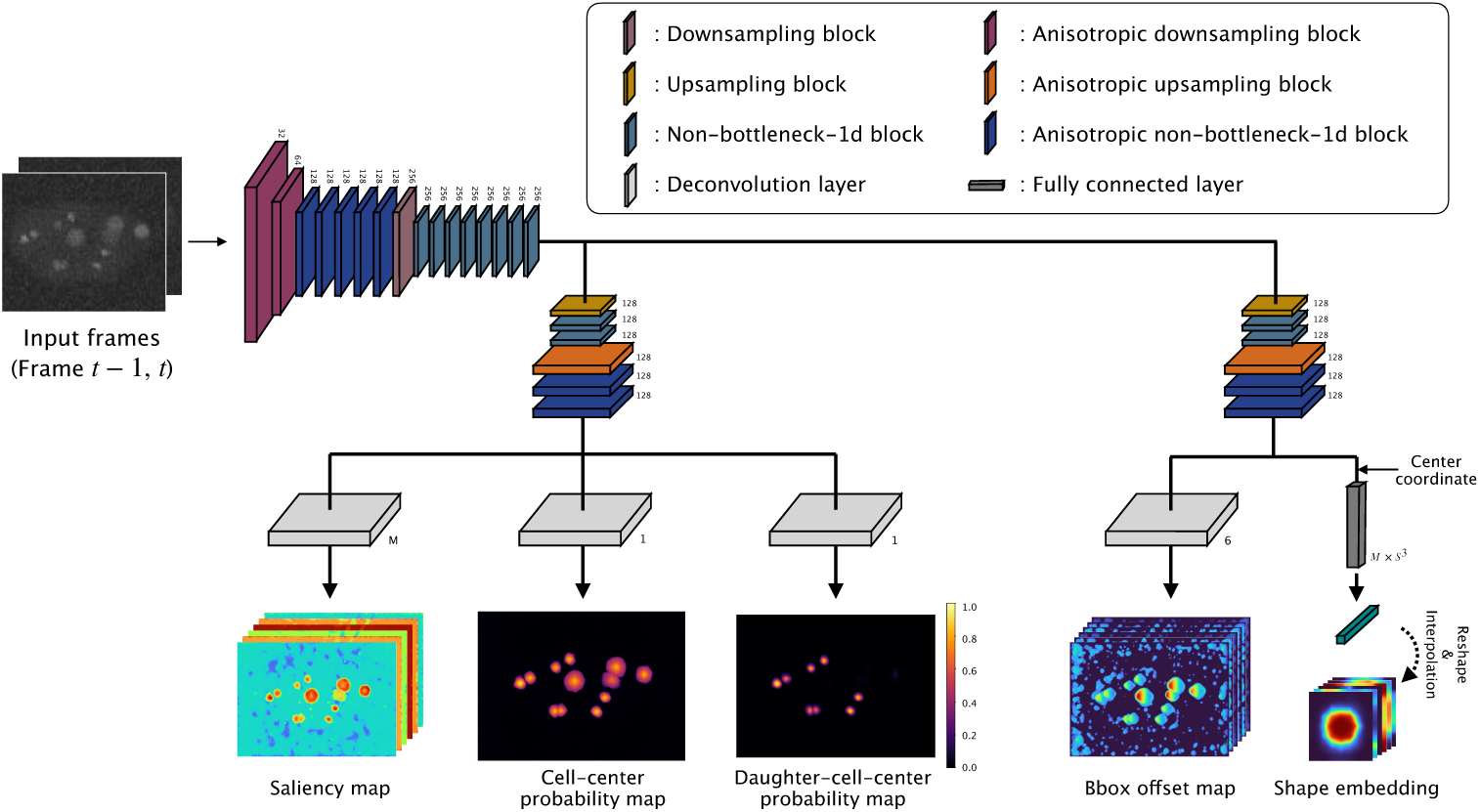
Network architecture of TL^2^-track. The model is based on ERFNet [45], but incorporates two decoders and uses a modified channel configuration. The numbers shown for each layer indicate the number of output channels. The architecture shown illustrates the anisotropic 3D configuration used for the CTC datasets. For 2D inputs, the anisotropic blocks shown in the figure are replaced with the corresponding standard 2D blocks, respectively. The anisotropic blocks use convolutions restricted to the x-y plane and perform downsampling and upsampling only in the x-y plane, preserving the spatial resolution along the z-axis.

